# An integrated genomic, transcriptomic, and metabolomic resource for biosynthetic gene cluster characterization in *Myxococcus xanthus*

**DOI:** 10.64898/2026.12.18.775099

**Authors:** Przemysław Latoch, Olga Iwańska, Mariia Latoch, Mariusz Radkiewicz, Agata L. Starosta

## Abstract

*Myxococcus xanthus* is a model myxobacterium with a complex multicellular life cycle and a large genome carrying numerous biosynthetic gene clusters (BGCs) that encode diverse secondary metabolites. Here, we present an integrated genomic, transcriptomic, and metabolomic dataset for *M. xanthus* DK1622 designed to support comprehensive BGC characterization. Using a hybrid sequencing strategy combining long and short reads, we generated a complete chromosome assembly with functional and metabolic pathway annotations. Furthermore, global transcriptomic and metabolomic profiles were generated by RNA-Seq and LC-HRMS, respectively, from cultures grown on three solid media with distinct nutrient compositions - CTT (Casitone-Tris), V6 (amino acid-glucose-rich), and INA5 (glycerol-plant nitrogen medium) at 24, 48, and 72 h. Technical validation confirmed high genome completeness and sequence accuracy, alongside strong transcriptomic and metabolomic replicate reproducibility across media and time points. All raw and processed multi-omic records are publicly available. This resource enables systematic correlation of BGC transcriptional dynamics with metabolite production and facilitates natural product discovery in myxobacteria.

## Background & Summary

Natural products (NP) are small bioactive molecules produced by living organisms from all domains of life. In nature, they serve complex ecological roles including competition, signalling, defence or predation and as such, they do not take part in core metabolic processes and are thus collectively called secondary metabolites (SM). However NPs, especially of microbial origin, are an important source of clinically relevant drugs including antibiotics, anticancer agents and immunosuppressants, and have found applications in agriculture, food industry and cosmetics. Bacterial secondary metabolites exhibit remarkable diversity in terms of scaffolds and include polyketides, nonribosomal peptides, ribosomally synthesised and post-translationally modified peptides, terpenoids, aminoglycosides and many, many more. Genes required for regulation, synthesis, transport and often self-resistance to the SMs are encoded together in a bacterial genome, within a biosynthetic gene cluster (BGC)^1^. Advancements in genomic sequencing, comparative genomics and bioinformatic approaches have revealed a multitude of diverse BGCs, including those from uncultured bacteria. However, it has been estimated that only 3% of the NPs encoded in bacterial genomes have been experimentally characterised since under laboratory conditions, the majority of BGCs are silent or weakly expressed^2^. In order to induce SM production, several solutions have been applied with varying levels of success, including heterologous expression of BGCs, production elicitation with chemical stressors and SM precursors or in co-cultures^3^. The field then turned to the four main omics approaches, including genomics, proteomics, metabolomics and transcriptomics based methods, which allow for non-targeted analyses, rendering them more robust tools, can aid the discovery of hidden biosynthetic pathways and facilitate optimisation and fine-tuning of production conditions^4^. The cutting-edge approaches however aim to integrate multiple omics technologies, with example being an emerging field of metabologenomics^5^. Understanding transcription regulation and metabolic capacities of the SM producer strains has also recently gained more attention^3^. Here, we present a well-described, reference multi-omics resource for *M. xanthus* DK1622 that combines genome sequence, RNA-Seq profiles, and LC-HRMS metabolomic data across three growth media and three timepoints, placing the transcriptional landscape in the context of the metabolites detected and thereby allowing to link expressed metabolic pathways to their chemical output.

Myxobacteria are Gram-negative, rod-shaped bacteria, recently reclassified into a new phylum Myxococcota^6^. They are soil-dwelling bacteria, one of the most abundant in soils worldwide, yet also one of the most difficult to isolate and least cultured bacteria, with many unclassified species. Myxobacteria exhibit several social behaviours including gliding, formation of multicellular fruiting bodies, cell differentiation into spherical spores and wolfpack-like predation on bacteria and fungi. They are relatively new and promising medicinal resource microorganisms producing distinct chemical scaffolds with diverse and novel action mechanisms^7^. *Myxococcus xanthus* DK1622, a model myxobacterial species, has a large GC-rich genome, (9.14 Mbp, ∼70% GC content), with a high proportion of the genome devoted to BGCs (at least 8.6%), characteristic for the phylum^8^. According to genomic analyses with antiSMASH^9^, *M. xanthus* DK1622 encodes 24 BGCs, out of which the corresponding SMs have been experimentally identified for only nine clusters, emphasizing the biosynthetic potential of this strain^7^.

The aim of this study was to address how both the nutritional context and growth phase reshape the transcriptional programme and the metabolites recovered from the spent media extracts, thereby providing a framework for connecting BGC expression to chemical output in a model myxobacterium *M. xanthus* DK1622. This was performed by whole genome sequencing, RNA-Seq and LC-HRMS of bacterial metabolites, resulting in an annotated genome with integrated metabolomic and transcriptomic datasets from diverse growth conditions (Fig. 1). *M. xanthus* was grown on three different microbiological media varying in nitrogen source, carbon load and micronutrients, and harvested at three different timepoints. We used the standard *M. xanthus* medium CTT (Casitone-Tris based) as a reference, a rich amino acid-glucose medium favouring biomass production and primary metabolism but also containing potential amino acid precursors, and a glycerol-plant nitrogen medium – less defined and potentially more permissive for condition specific or cryptic BGC expression. The media selection was driven by spanning a contrasting range of nutrients rather than isolating a specific variable. Solid surface cultivation was selected over submerged cultures due to the varied secondary metabolite production potential of soil-dwelling microbes on solid media^10^. The biomass was harvested after 24, 48, and 72 h of growth at 32°C, and used for total RNA extraction, in two biological replicates, in two batches (n=4 per condition). The extracts for metabolomic analysis were prepared from the solid media cultures (approximately 30 ml of medium per extraction) at three timepoints (24, 48, and 72 h of growth at 32°C), in three biological replicates and in parallel to the RNA-Seq samples. First, the aqueous extracts of spent media were obtained, to which XAD-16 adsorber resins were then added and incubated. The resin was then washed with methanol to recover the adsorbed organic compounds, and the resulting extracts were concentrated by evaporation. The XAD-16 resin based extraction was performed to improve sample complexity by capturing semi-polar to non-polar metabolites for downstream LC-HRMS. As controls, abiotic media extracts were prepared employing the same extraction method. All datasets are publicly available: whole-genome sequencing data under NCBI BioProject PRJNA1479593^11^ (with the assembled chromosome deposited in DDBJ/ENA/GenBank under accession JCAFXF000000000^12^), RNA-Seq data in the NCBI Gene Expression Omnibus (GEO) under accession GSE337295^13^, and LC-HRMS metabolomics data in MetaboLights under accession MTBLS16304^14^.

**Figure 1.**
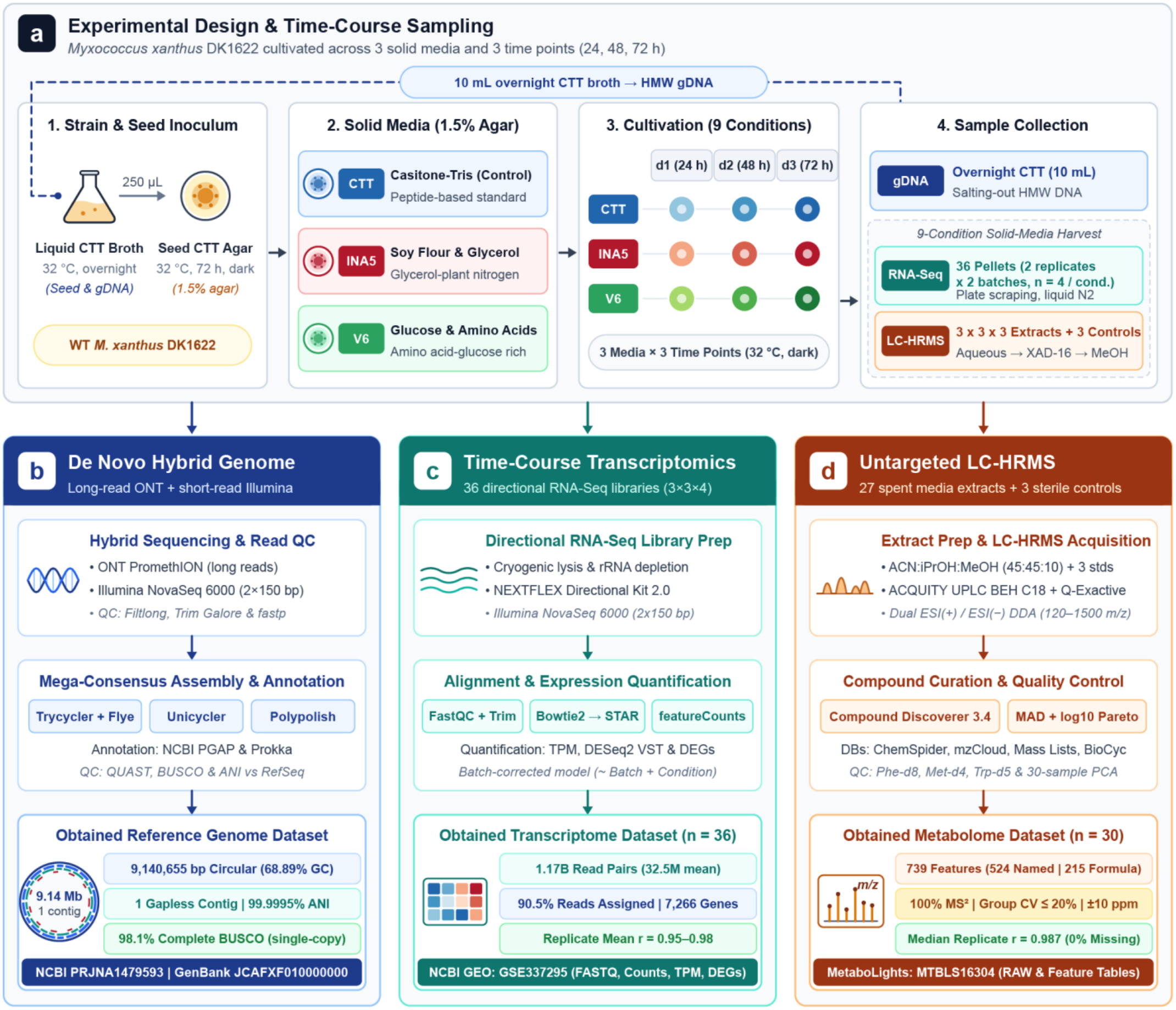
Experimental design, multi-omics workflows, and summary of the integrated *Myxococcus xanthus* DK1622 datasets. **(a)** Cultivation and sampling. Wild-type *M. xanthus* DK1622 was grown overnight in CTT broth (32 °C); 10 mL was used for high-molecular-weight genomic DNA (HMW gDNA) extraction via salting-out (dashed blue path), while 250 µL aliquots were plated on CTT agar (1.5%, 72 h, 32 °C, dark). Seed cultures inoculated three solid media: CTT (Casitone-Tris control), INA5 (soy flour and glycerol), and V6 (glucose and amino acids), harvested at 24 h (d1), 48 h (d2), and 72 h (d3) (32 °C, dark; 3x3 conditions). Biomass was harvested by scraping & flash freezing resulting in 36 pellets for RNA purification. Aqueous extracts were prepared from spent solid medium (cell free); XAD-16 resins were added, and washed with methanol, then concentrated by evaporation to yield 27 samples (9 × 3); abiotic media extracts were used as controls. **(b)** Hybrid genome assembly. HMW gDNA sequenced by ONT PromethION and Illumina NovaSeq 6000 (2×150 bp) was filtered (Filtlong, Trim Galore!, fastp), combined into a mega-consensus (Trycycler + Flye, Unicycler, Polypolish), and annotated (NCBI PGAP, Prokka). Validation (QUAST, BUSCO, FastANI) confirmed a gapless 9,140,655 bp circular chromosome (68.89% GC, 99.9995% ANI, 98.1% complete single-copy BUSCOs; PRJNA1479593, JCAFXF010000000). **(c)** Directional RNA-Seq. Cryogenically lysed, rRNA-depleted NEXTFLEX Kit 2.0 libraries (n = 36) were sequenced (NovaSeq 6000, paired 2x150bp), processed (FastQC, Trim Galore!, Bowtie2, STAR, featureCounts), and quantified via TPM and DESeq2 (∼ Batch + Condition), yielding 1.17 billion read pairs (32.5 million mean/sample), 90.5% assigned reads, 7,266 mean genes, and replicate r = 0.95–0.98 (GSE337295). **(d)** Untargeted LC-HRMS. Methanol extracts were treated with ACN:iPrOH:MeOH (45:45:10) with three internal standards (Phe-d8, Met-d4, Trp-d5) and analyzed on ACQUITY UPLC BEH C18–Q-Exactive in dual ESI(+)/ESI(−) DDA mode (120–1,500 *m/z*). Compound Discoverer 3.4 curation (ChemSpider, mzCloud, Mass Lists, BioCyc) with MAD normalization, log10–Pareto scaling, and PCA yielded 739 MS²-confirmed features (524 named, 215 formula-annotated; Group CV ≤ 20%, ±10 ppm, 0% missing, median r = 0.987; MTBLS16304).

Expression of BGCs remains one of the biggest challenges of modern NP discovery^15^. Whether a cryptic cluster is to be expressed by a native or a heterologous host, SM production depends on transcription regulation and metabolic capacity of the producer strain, and this dependency has only recently gained more recognition^3^. Untargeted approaches, particularly integrated multi-omics analyses, therefore have the potential to elucidate the links between gene expression regulation and metabolism and lead to more rational frameworks for NP production. We anticipate these single strain, nine-condition datasets presented here will support such endeavours, especially in pattern-recognition approaches, exploration and benchmarking of BGCs expression prediction and pathway-product relationship, as well as a contribution to larger training efforts.

## Methods

### Strains and Growth Conditions

Wild-type *Myxococcus xanthus* strain DK1622 was used in this study. *M. xanthus* was grown overnight in CTT broth (1% Casitone; 1 mM KH2PO4; 8 mM MgSO4; 10 mM Tris-HCl, pH 7.6) from 25% glycerol stock, at 32°C with shaking, in the dark. The culture in exponential phase was used to inoculate CTT agar plates (1.5% agar; 250 ul of culture per plate) to produce seed cultures for the transcriptomic and metabolomic experiments as passaging from solid to solid state culture yielded more reproducible and uniform growth compared to using inoculum from a submerged culture. Seed cultures were cultivated at 32°C, in the dark, for 72h. The biomass was used to heavily inoculate three different solid media: CTT (control), V6 (amino acid-glucose rich medium: 5 g/L peptone, 5 g/L meat extract, 5 g/L yeast extract, 20 g/L glucose, 3 g/L casamino acids, 1.5 g/L NaCl, pH7, 1.5% agar) and INA5 (glycerol-plant nitrogen medium: 15 g/L soy flour, 5 g/L CaCO3, 30 ml/L glycerol, 2 g/L NaCl, pH 7.3, 1.5% agar). The plates were grown for 24h, 48h and 72h at 32°C in the dark (Fig. 1a).

### Genomic DNA isolation, library preparation and sequencing

High-molecular-weight genomic DNA was isolated from an overnight culture of *M. xanthus* DK1622 using a modified salting-out method^16^ (Fig. 1a). *M. xanthus* was cultivated in CTT broth as described above. 10ml of the overnight culture were harvested by centrifugation (4000 rpm, 15 min) and flash frozen. Lysis was performed by grinding of the frozen biomass using mortar and pestle. The pulverised cells were resuspended in 3 ml SET buffer (75 mM NaCl, 25 mM EDTA pH 8, 20 mM Tris-HCl pH 7.5). RNase A (10 µl of 10 mg/ml) was added and incubated for 10 min at RT followed by addition of proteinase K (0.5 mg/ml) and SDS (1%). Samples were gently mixed by inversion and incubated at 55°C for 1h. Next, 1.2 ml of 5M NaCl was added and mixed by inversion, followed by addition of 3 ml chloroform and 30 min incubation at RT with inversion. Samples were then centrifuged at 4500 x g for 15 min and supernatants harvested. 0.6 vol of isopropanol was added and mixed gently by inversion. High molecular weight genomic DNA was spooled onto a disposable loop, air dried and dissolved in sterile water.

To generate a complete *de novo* reference genome, we employed an integrated hybrid sequencing, assembly, and annotation workflow combining short and long reads (Fig. 1b). For short-read sequencing, a genomic DNA library was prepared using the VAHTS Fg DNA Library Prep Kit for Illumina (Vazyme) following standard protocols. Sequencing was performed on the Illumina NovaSeq 6000 platform to generate 150 bp paired-end reads. For long-read sequencing, the library was constructed using the Native Barcoding Kit 96 (SQK-NBD114-96, Oxford Nanopore Technologies, ONT). The long-read library was sequenced on the PromethION platform (Oxford Nanopore Technologies).

### Whole-genome sequencing data preprocessing

Raw Illumina paired-end reads underwent adapter removal and initial quality trimming using Trim Galore! (v0.6.10)^17^, with parameters set to retain reads with a minimum Phred quality score of 20 and to remove terminal N bases (--nextseq 20 --trim-n). The trimmed short reads were subsequently filtered using fastp (v0.24.0)^18^ to obtain the final clean dataset. Raw ONT long reads were quality- and length-filtered using Filtlong (v0.2.1)^19^; reads shorter than 2,000 bp were discarded (--min_length 2000), and only the top 90% of reads based on quality scores were retained for downstream analyses (--keep_percent 90).

### Genome assembly and polishing

The complete genome of *M. xanthus* DK1622 was assembled using a highly robust, multi-assembler hybrid approach. Initially, the filtered ONT long reads were subsampled into 12 independent subsets using Trycycler (v0.5.5)^20^. Each subset was independently assembled *de novo* using Flye (v2.9.5)^21^ (--nano-raw). The 12 generated assemblies were subjected to Trycycler’s standard pipeline (clustering, reconciliation, multiple sequence alignment, read partitioning, and consensus generation) to form a high-quality structural consensus. The resulting Trycycler consensus was then polished with Polypolish (v0.6.0)^22^ using the clean Illumina paired-end reads, which were mapped to the assembly with BWA-MEM (v0.7.18)^23^ (-a parameter to output all alignments).

To achieve the ultimate sequence accuracy and structural integrity, an overarching mega-consensus assembly was generated. This involved parallel generation of two additional whole-genome assemblies: an independent ONT-only assembly using Flye (followed by Polypolish correction) and a classic Illumina-ONT hybrid assembly utilizing Unicycler (v0.5.1)^24^. Trycycler was then employed a final time to structurally combine the three highly accurate assemblies (Trycycler+Polypolish, Flye+Polypolish, and Unicycler) into a single, ultimate mega-consensus final assembly.

### Genome annotation

Initial functional and structural predictions were performed using Prokka (v1.14.6)^25^ and Prodigal (v2.6.3)^26^ (-p meta). Comprehensive functional annotation and KEGG^27^ metabolic pathway mapping were carried out using MicrobeAnnotator (v1.0.4)^28^ coupled with the DIAMOND^29^ search engine. The final genome sequence deposited in the GenBank database was officially annotated using the NCBI Prokaryotic Genome Annotation Pipeline (PGAP)^30,31^.

### RNA Isolation, Library Preparation, and Sequencing

Biomass was harvested at three timepoints (after 24h, 48h, and 72h of growth) from three different solid media (CTT, V6 and INA5) by scraping from the plates’ surface with disposable spreaders and flash freezing in liquid nitrogen. Samples were harvested in duplicates and in two separate batches, resulting in four replicates per condition (yielding a total of 36 RNA samples; Fig. 1a). Cell lysis was performed by grinding frozen cell pellets in cooled mortar, with aluminium oxide (to act as abrasive), and lysis buffer (20 mM Tris pH 7.6, 10 mM MgAcetate, 150 mM KAcetate, 0.4% Triton X-100, 6 mM β-mercaptoethanol, 1 mM chloramphenicol, 2 mM GMP-PNP, and 100 U/mL DNase I)^32^.

Total RNA was purified from the lysates using the Zymo RNA Clean & Concentrator-25 kit. rRNA depletion was performed with the NEBNext rRNA Depletion Kit (Bacteria; New England Biolabs). Preparation of cDNA sequencing libraries was performed using the NEXTFLEX Rapid Directional RNA-Seq Kit 2.0 (PerkinElmer) with NEXTFLEX Unique Dual Index Barcodes (PerkinElmer), according to the manufacturer’s guidelines. Sequencing was performed on an Illumina NovaSeq 6000 sequencer (Fig. 1c). rRNA depletion, library preparation, and sequencing were carried out by weseq.IT (Rybnik, Poland).

### RNA-Seq Data Analysis

The quality of raw paired-end reads was evaluated using FastQC (v0.12.1)^33^. Adapter sequences, low-quality bases, and artificial poly-G tails were removed using Trim Galore! (v0.6.10) with parameters set to --nextseq 20 --trim-n --paired. In silico depletion of ribosomal RNA (rRNA) and transfer RNA (tRNA) was carried out by aligning trimmed reads against custom *Myxococcus xanthus* rRNA and tRNA sequence databases using Bowtie2 (v2.5.5)^34^. Filtered clean reads were mapped to the reference genome (NCBI assembly GCF_000012685.1_ASM1268v1)^35^ using the STAR aligner (v2.7.11b)^36^ with parameters --alignIntronMax 1 and --outFilterMultimapNmax 12. Alignments were sorted with sambamba (v1.0.1)^37^, and gene-level read counts were quantified using featureCounts (v2.1.1)^38^ in paired-end, reverse-stranded mode (-p --countReadPairs -s 2). Gene expression levels were normalized to Transcripts Per Million (TPM) for cross-sample comparisons. Differential gene expression (DEG) analysis was performed in the R (v4.6.2) statistical environment^39^ using the DESeq2 package (v1.50.2)^40^, applying a design formula that accounted for both technical batch and experimental condition (∼ Batch + Condition). Lowly expressed genes (total count < 10) were excluded prior to statistical testing. Significantly differentially expressed genes were identified using a Benjamini-Hochberg adjusted p-value < 0.05 and an absolute log₂ fold change (|log₂FC|) ≥ 1 (Fig. 1c).

### Extract preparation for Metabolomic analysis

Extracts were prepared from solid media cultures after 24h, 48h, and 72h of growth on CTT, V6 and INA5 media. Each sample was prepared from a single standard Petri dish, in three replicates, resulting in 27 samples. Biomass was disposed of by scraping from the plates’ surface with disposable spreaders, as described above. The solid media were crushed in a 30 ml disposable syringe, squeezed through a sterile gauze, and finally filtered through a filter paper to obtain aqueous extracts. 2 g of rinsed XAD-16 beads were added to the aqueous extracts and incubated at 4°C overnight. XAD-16 beads were retrieved and incubated at 4°C overnight with 10ml of methanol. The methanol extracts were concentrated by evaporation under a fume hood to approximately 50% of their initial volume. As controls, methanol extracts of sterile culture media were prepared using the same procedure (Fig. 1a).

### Metabolomic Analysis using LC-HRMS

The untargeted analysis of bacterial media extracts was achieved using ACQUITY UPLC system coupled with Q-Exactive Orbitrap mass spectrometer (Fig. 1d). Metabolite extraction started with mixing 50 µL of methanol extract with 250 µL of ice-cold extraction solvent (acetonitrile:isopropanol:methanol, 45%/45%/10%, v/v/v) containing 3 internal standards (phenylalanine-d8, tryptophan-d5 and methionine-d4). Samples were then vortexed for 10 min at 1200 RPM, 8°C using Eppendorf ThermoMixer® C. They were then centrifuged for 10 min at 14 000 RPM, 4°C and evaporated to dryness at 40°C using gentle nitrogen flow. Dry residues were reconstituted in 10% methanol solution and subjected to LC-MS analysis.

Metabolite separation was achieved using ACQUITY UPLC BEH C18 (130Å, 1.7 µm, 2.1 mm, 100 mm) column. Mobile phase A consisted of 0.1% formic acid in MQ water and mobile phase B of LC-MS grade acetonitrile with 0.1% formic acid. The gradient started and was maintained at 1% for 3.0 min. Next, it increased to 40% B till 13.0 min. It ramped to 100% B till 15.0 min and was kept constant for next 3 min. At 18.01 the gradient changed back to initial conditions. The total run time was 20.0 min, flow was maintained at 0.4 mL/min throughout the whole gradient, and column oven was kept at 45°C.

Mass spectra were acquired using Data-Dependent Acquisition mode (DDA) in both positive and negative electrospray ionization (ESI) modes. Both tune and DDA parameters were similar to those used in previous analyses^41^ with slight modifications. Briefly: the capillary voltage was 4.0 kV and 3.5 kV in positive and negative ESI modes respectively, the S-lens RF 35.0 [a.u.], heated capillary 350°C and capillary transfer tube 320°C. Ions were searched across 120 to 1500 m/z scan range, with TopN = 8, MS1 resolution 70,000 and AGC Target 1.0×10^6^. Normalized stepped collision energy was used of 20, 30 and 40 to collect fragmentation spectra.

Acquired RAW files were uploaded to Compound Discoverer 3.4 (Thermo Scientific). An in-house workflow previously described by Kołodziejska *et al.*^41^ was used with several modifications to adjust for bacterial media. The workflow tree consisted of: Select Spectra node, Align Retention Times node (adaptive curve, maximum time shift 2.0 min, mass tolerance 5.0 ppm), Detect Features node (mass tolerance 7.5 ppm, min. peak intensity of 1.0×10^6^ and average peak width of 0.2 min), Group Features node (mass tolerance 7.5 ppm, RT tolerance 0.5 min and peak rating threshold of 6.0), Assemble Compounds node (mass tolerance 7.5 ppm, base ions of [M+H]+, [M+Na]+1 and [M-H]-1), Fill Gaps (mass tolerance 7.5 ppm and S/N threshold of 1.5), Mark Background (max. sample/blank 5) and Normalize Areas (Median Absolute Deviation). ChemSpider^42^, Mass Lists, mzCloud^43^ and BioCyc pathways (for *Myxococcus xanthus*)^44^ databases were selected for compound identification. FISh and mzLogic scoring algorithms were applied to rank best candidates based on chemical composition and spectral fit. Filtering criteria were applied: annotated mass difference must be between −10 and 10 ppm, MS2 is not No MS2, Peak Rating≥5, RT≥0.5 min, Group CV is ≤20%. Only compounds passing those were subjected for further analysis. From the filtered compound table, the three spiked deuterated internal standards (phenylalanine-d8, methionine-d4, and tryptophan-d5) were separated for dedicated analytical quality control, retaining 739 biological features for downstream evaluation. Subsequent statistical processing and quality-control analyses were performed in R (v4.6.2) using MetaboAnalystR (v4.2)^45^, retaining the Compound Discoverer MAD-normalized (Median Absolute Deviation) peak areas without additional sample-wise normalization (rowNorm = “NULL”), followed by generalized log₁₀ transformation (transNorm = “LogNorm”) and Pareto scaling (scaleNorm = “ParetoNorm”). Principal Component Analysis (PCA) across all 30 samples (27 bacterial media extracts and 3 sterile media controls) was computed with base R prcomp (center = TRUE, scale. = FALSE).

## Data Records

All raw genomic sequence data and the final assembled genome have been deposited in the National Center for Biotechnology Information (NCBI) under the BioProject accession number PRJNA1479593^11^ and BioSample accession number SAMN60983052. The raw sequencing reads are publicly available in the Sequence Read Archive (SRA). The long-read ONT data can be accessed under the run accession number SRR39215868, while the short-read Illumina paired-end data are available under the run accession number SRR39215869. The final, completely resolved, single-contig *Myxococcus xanthus* DK1622 chromosome sequence has been deposited at DDBJ/ENA/GenBank under the accession JCAFXF000000000^12^. The version described in this paper is version JCAFXF010000000.

All raw RNA-Seq data and processed files (gene counts, normalized counts, and differential expression results) have been deposited in the Gene Expression Omnibus (GEO) repository under accession number GSE337295^13^.

All raw LC-HRMS data files (.raw format) and processed metabolite identification and quantification tables have been deposited in the MetaboLights repository^46^ under the accession code MTBLS16304^14^.

## Technical Validation

### Whole-genome sequencing validation

#### Assembly structural integrity and taxonomic identity

The structural integrity and contiguity of the intermediate and final assemblies were evaluated using QUAST (v5.2.0)^47^. The implementation of the triple-pipeline mega-consensus approach successfully resolved the genome into a single, complete, gapless circular contig of 9,140,655 base pairs with a GC content of 68.89% (7,314 CDS, 12 rRNA, and 79 tRNA genes; Fig. 2a).

**Figure 2.**
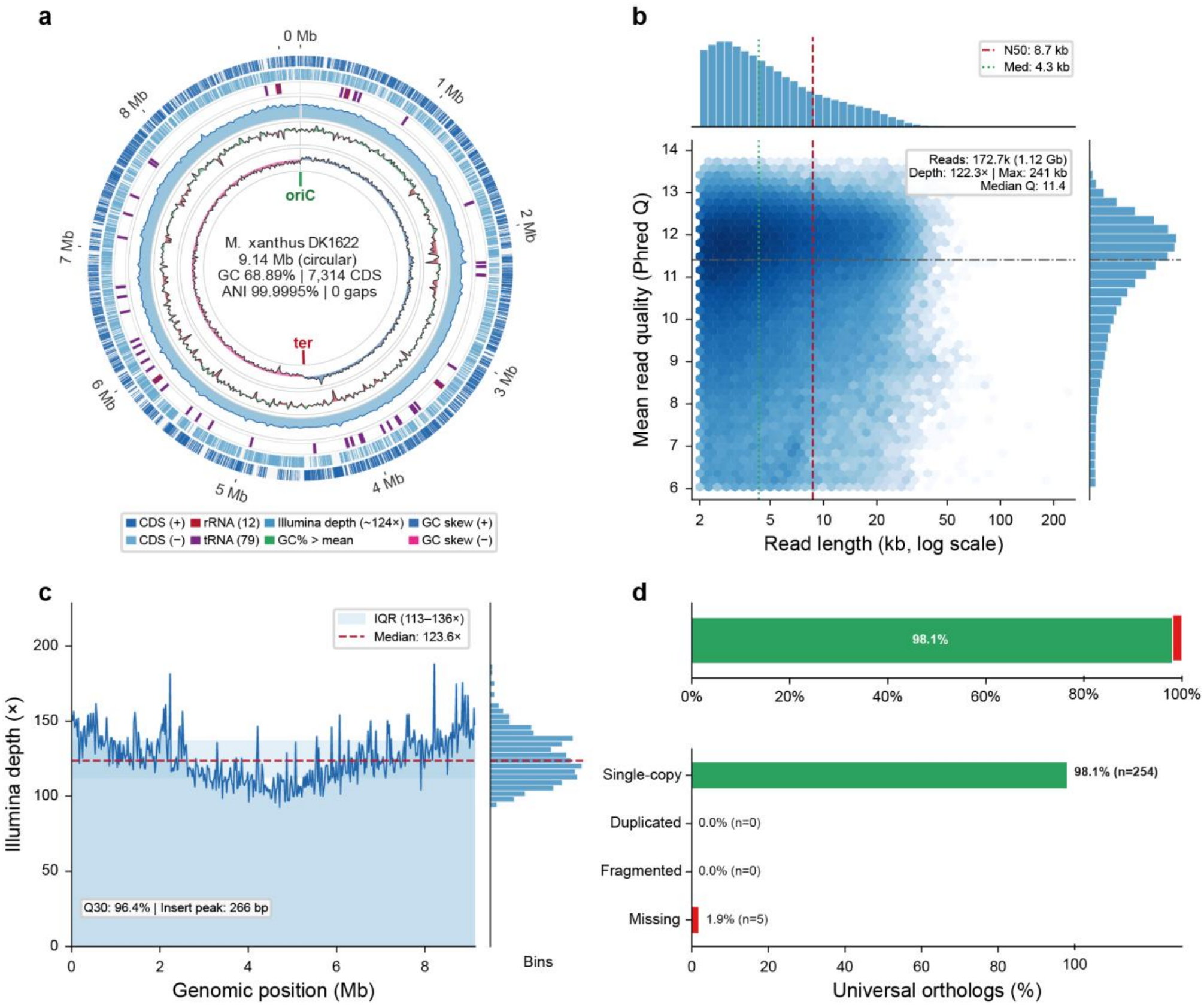
Technical validation, structural integrity, and completeness of the hybrid *Myxococcus xanthus* DK1622 genome assembly. **(a)** Circular map of the complete *de novo* assembled *M. xanthus* DK1622 chromosome (9,140,655 bp, 68.89% GC, 7,314 CDS, 99.9995% Average Nucleotide Identity [ANI] to NCBI RefSeq GCF_000012685.1, zero gaps). Concentric tracks from outer to inner display genomic coordinates (Mb), coding sequences on the forward (+) and reverse (−) strands, ribosomal RNA (12 rRNA genes) and transfer RNA (79 tRNA genes) loci, Illumina sequencing depth across 20 kb windows (∼124× median), GC content deviation from the genome-wide mean (68.89%), GC skew ((G−C)/(G+C)), and inferred replication origin (oriC) and terminus (ter) positions. **(b)** Two-dimensional hexbin density plot of filtered Oxford Nanopore Technologies (ONT PromethION) long-read lengths (log10 scale) versus error-averaged mean Phred quality scores (Q), accompanied by marginal histograms (172,688 reads; 1.12 Gb total yield; 122.3× genome coverage; read N50 = 8.7 kb; median length = 4.3 kb; maximum read length = 241.0 kb; median Q = 11.4). **(c)** Illumina NovaSeq 6000 primary-alignment sequencing depth profile computed in 20 kb windows across the 9.14 Mb chromosome alongside its marginal depth distribution histogram, showing uniform coverage across the assembly (median 123.6×; interquartile range 113–136×; Q30 = 96.4%; insert size peak = 266 bp). **(d)** Universal single-copy ortholog completeness assessment evaluated by BUSCO (v5.8.2) against the deltaproteobacteria_odb10 lineage dataset (n = 259 markers), demonstrating 98.1% complete recovery (98.1% single-copy, n = 254; 0.0% duplicated, n = 0; 0.0% fragmented, n = 0; and 1.9% missing, n = 5).

To verify taxonomic identity and overall sequence concordance, an Average Nucleotide Identity (ANI) analysis was performed using FastANI (v1.34)^48^ against the NCBI RefSeq reference genome of *M. xanthus* DK1622 (GCF_000012685.1; 9,139,763 bp)^35^. The comparison yielded an ANI of 99.9995% (Fig. 2a), confirming strain identity and near-complete nucleotide concordance with the established reference.

#### Sequencing read quality and genome coverage

The long-read sequencing data were filtered through Filtlong to guarantee that only the highest quality reads (top 90%) with significant lengths (≥ 2,000 bp) were utilized for the initial graph construction, drastically minimizing base-calling errors and structural misassemblies (172,688 reads; 1.12 Gb total yield; 122.3× genome coverage; read N50 = 8.7 kb; median length = 4.3 kb; maximum length = 241.0 kb; median Phred Q = 11.4; Fig. 2b).

The quality of the short-read sequencing data was rigorously assessed before and after processing using FastQC (integrated within Trim Galore!) and fastp, ensuring the removal of low-quality bases and sequencing adapters (Q30 = 96.4%; insert size peak = 266 bp). Mapping of the clean Illumina reads back to the assembled 9.14 Mb chromosome confirmed uniform sequencing depth across the entire genome (median 123.6×; interquartile range 113–136×; Fig. 2c).

#### Gene-space completeness

Furthermore, the completeness of the gene space and recovery of universal single-copy orthologs were systematically validated using BUSCO (v5.8.2)^49^ against the *deltaproteobacteria_odb10* lineage dataset (n = 259 markers). The BUSCO analysis verified a near-perfect recovery of essential genes, 98.1% complete single-copy orthologs (n = 254), with 0.0% duplicated, 0.0% fragmented, and 1.9% missing (n = 5; Fig. 2d), demonstrating the high accuracy and robust completeness of the hybrid mega-consensus genome assembly.

### RNA-Seq data validation

#### Read quality and processing

To ensure high-quality transcriptomic data for downstream analyses, a rigorous preprocessing pipeline was applied. Raw sequencing reads were first assessed for quality using FastQC (v0.12.1). Adapter sequences and low-quality sequences were removed using Trim Galore! (v0.6.10). Sequences corresponding to tRNA and rRNA were subsequently eliminated using the Bowtie2 tool (v2.5.5). Supplementary Table 1a details the per-sample counts of raw reads, reads after trimming, rRNA and tRNA depletion rates, and retained filtered reads, while aggregate summary statistics are provided in Supplementary Table 1b.

#### Mapping and normalization

The preprocessed clean reads were mapped to the *Myxococcus xanthus* DK1622 genome using STAR (v2.7.11b). Uniquely mapped reads were counted using featureCounts (v2.1.1). Per-sample alignment metrics (uniquely mapped reads, multi-mapping reads, and unmapped reads), featureCounts assignments, and numbers of detected genes are reported in Supplementary Table 1a, with summary statistics across all libraries provided in Supplementary Table 1b and mean assigned read pairs per condition shown in Fig. 3a. Read counts were normalized using the Transcripts Per Million (TPM) method to allow for direct and objective comparisons of gene expression levels across different samples and experimental conditions. For differential expression analysis, unnormalized raw counts were processed using the DESeq2 (v1.50.2) standard workflow.

**Figure 3.**
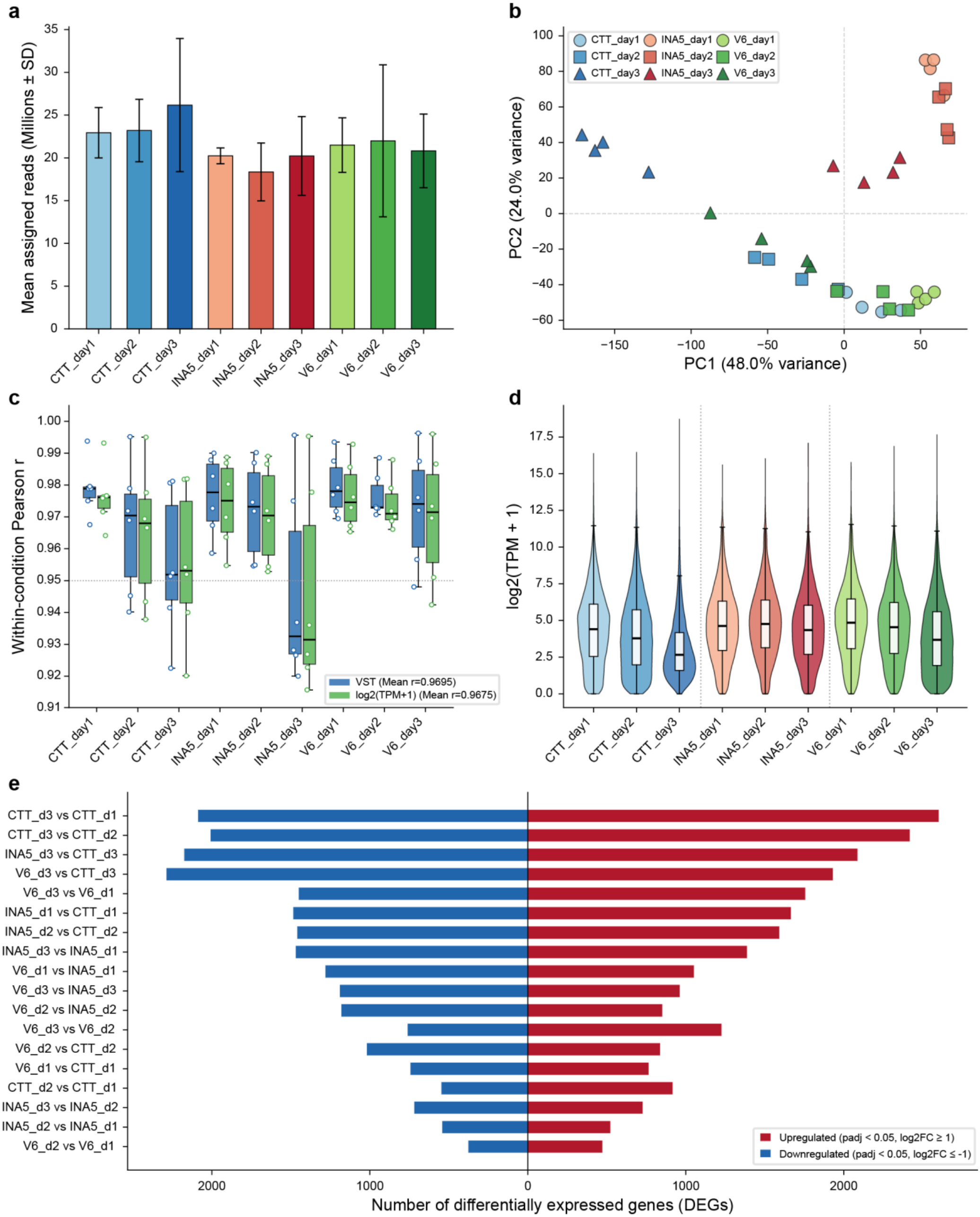
Technical validation and quality assessment of *Myxococcus xanthus* RNA-Seq profiling across media and developmental time points. **(a)** Mean library size (total assigned read pairs in millions ± SD) across the nine experimental conditions (three media × three developmental time points). **(b)** Principal Component Analysis (PCA) based on log₂(TPM + 1) normalized expression values across all 36 samples (PC1 = 48.0% variance, PC2 = 24.0% variance; 72.0% cumulative variance). Biological replicates cluster tightly, with PC1 primarily capturing temporal transcriptional progression from day 1 to day 3 (most pronounced in CTT and V6) and PC2 mainly separating INA5 from CTT and V6 cultures, resulting in distinct medium- and time-point-specific trajectories. counts (blue) and log₂(TPM + 1) normalized values (green). White jitter points indicate individual pairwise comparisons; the dashed line marks the r = 0.95 quality threshold. **(c)** Distribution of within-condition pairwise Pearson correlation coefficients (r) between biological replicates across all nine experimental conditions, comparing VST-transformed **(d)** Global gene expression level distributions across the nine experimental conditions (CTT, INA5, and V6 across days 1–3) shown as wide violin plots with overlaid quartile boxplots for log₂(TPM + 1) normalized values. **(e)** Diverging horizontal bar chart summarizing the number of significantly up-regulated (red; log₂FC ≥ 1, padj < 0.05) and down-regulated (blue; log₂FC ≤ −1, padj < 0.05) genes determined by DESeq2 across biologically relevant pairwise comparisons (within-medium across time points and between media at matched time points).

#### Global dataset validation and reproducibility

Following read processing, alignment, and normalization, we assessed global dataset structure, replicate reproducibility, and biological sensitivity. Principal Component Analysis (PCA) was conducted on log₂(TPM + 1)-normalized expression values to explore global data structure and variability. The analysis confirmed distinct clustering of samples by growth medium (CTT, V6, INA5) and temporal progression across consecutive days of cultivation (PC1 = 48.0%, PC2 = 24.0%), indicating high consistency between biological replicates (Fig. 3b). The reproducibility of biological replicates was further assessed by calculating within-condition pairwise Pearson correlation coefficients on both DESeq2 Variance Stabilizing Transformation (VST) and log₂(TPM + 1) data across all media and time points (Fig. 3c; Supplementary Table 1c). Furthermore, violin plots of log-transformed TPM values confirmed comparable global distributions of gene expression levels across all nine experimental conditions, ensuring data quality for downstream analyses (Fig. 3d). Finally, to confirm the biological sensitivity of the dataset, we summarized differential gene expression results calculated using DESeq2, identifying significantly up- and down-regulated genes (padj < 0.05, |log₂FC| ≥ 1) across all pairwise time-point comparisons within each medium as well as between media at matched time points (INA5 vs CTT, V6 vs CTT, and V6 vs INA5; Fig. 3e).

### LC-HRMS metabolomics data validation

#### Feature curation, mass accuracy, and internal standard stability

Following curation and MAD normalization in Compound Discoverer 3.4 and separation of the three spiked deuterated internal standards for analytical quality control, 739 MS²-confirmed biological features were retained across all samples. Mass accuracy across the curated dataset was tightly centered near zero (median Δ*m/z* = −0.31 ppm within the ±10 ppm threshold), with 79.6% of features within ±3 ppm and 90.3% within ±5 ppm (Fig. 4a). The detected features spanned the 20-min C18 chromatographic gradient (RT = 0.64–19.22 min) and mass range (*m/z* = 122.1–1,347.9), comprising 524 named metabolites (70.9%) and 215 formula-annotated *m/z* @ RT features (29.1%; Fig. 4b, top). Analytical and extraction stability across all 27 bacterial media extracts was confirmed by the three deuterated internal standards (phenylalanine-d8 [M+H]⁺, methionine-d4 [M+H]⁺, and tryptophan-d5 [M−H]⁻), which displayed consistent MAD-normalized signal profiles and low median within-condition replicate CVs of 7.5%, 5.5%, and 10.7%, respectively (Fig. 4b, bottom).

**Figure 4.**
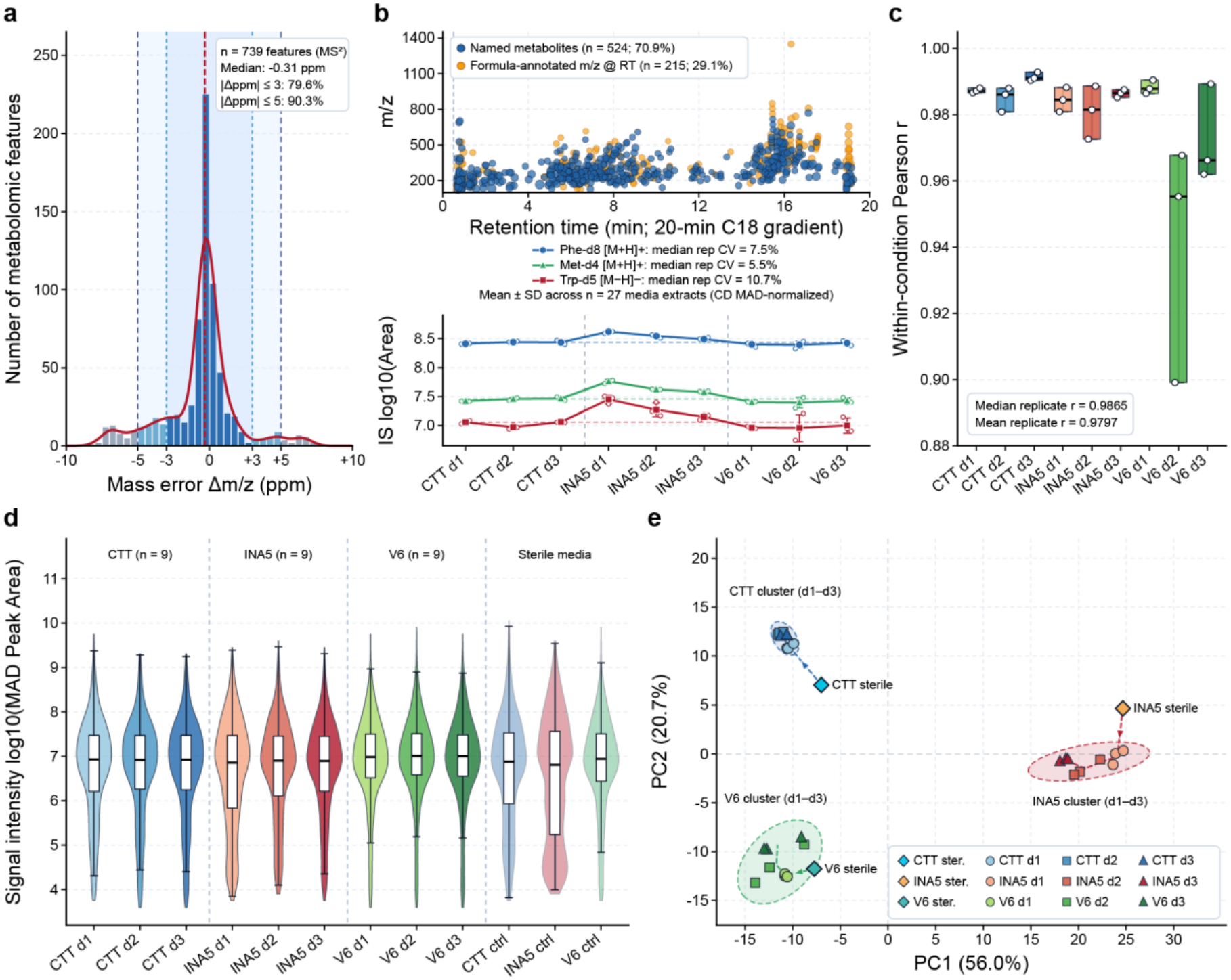
Technical validation and quality control of the untargeted LC-HRMS metabolomics dataset of bacterial media extracts. **(a)** High-resolution mass accuracy distribution (Δm/z in ppm) across all 739 MS²-confirmed biological features passing Compound Discoverer 3.4 curation (±10 ppm window; median = −0.31 ppm; 79.6% within ±3 ppm and 90.3% within ±5 ppm), overlaid with a Gaussian kernel density estimate (red curve). **(b)** Two-dimensional retention time (0.64–19.22 min; 20-min ACQUITY UPLC BEH C18 gradient, MQ water to acetonitrile, with 0.1% formic acid) versus m/z (122.1–1,347.9) chemical space coverage of the 739 biological features (524 named metabolites [70.9%], blue; 215 formula-annotated m/z @ RT features [29.1%], orange; point size scaled by log10[mean peak area]; top), paired with log10(MAD-normalized peak area) stability profiles (mean ± SD across n = 27 bacterial media extracts) and median within-condition replicate CVs (7.5%, 5.5%, and 10.7%) for the three spiked deuterated internal standards (phenylalanine-d8 [M+H]+, methionine-d4 [M+H]+, and tryptophan-d5 [M−H]−; bottom). **(c)** Distribution of within-condition pairwise Pearson correlation coefficients (r) between biological replicates calculated on log10-transformed MAD-normalized peak areas across the nine solid-media culture conditions (CTT, INA5, and V6 at d1–d3 [24, 48, and 72 h]; median replicate r = 0.9865, mean replicate r = 0.9797). **(d)** Global metabolome log10(MAD-normalized peak area) violin and quartile boxplot distributions across all nine bacterial culture conditions (n = 27 extracts; 0% missing values across 19,953 measurements) and uninoculated sterile media controls (CTT, INA5, and V6). **(e)** Principal Component Analysis (PCA) scores plot across all 30 samples (27 bacterial media extracts and three sterile media extract controls highlighted as diamonds; PC1 = 56.0%, PC2 = 20.7%; 76.7% cumulative variance) after log10 transformation and Pareto scaling, showing 95% confidence ellipses per culture-medium cluster and temporal trajectories (sterile → d1 → d2 → d3).

#### Reproducibility, intensity distributions, and multivariate structure

Biological replicate reproducibility across the nine solid-media conditions (CTT, INA5, and V6 at 24, 48, and 72 h; *n* = 3 per condition) was evaluated using pairwise Pearson correlation coefficients (*r*) on log₁₀-transformed MAD-normalized peak areas, confirming high consistency with a median replicate *r* of 0.9865 and a mean replicate *r* of 0.9797 (Fig. 4c). Violin plots of log₁₀-transformed MAD-normalized peak areas demonstrated uniform global intensity distributions across all nine bacterial culture conditions (*n* = 27 extracts, with complete quantitative coverage and 0% missing values across all 19,953 feature-by-sample measurements) and the three uninoculated sterile media controls (Fig. 4d). Principal Component Analysis (PCA) performed in R on log₁₀-transformed, Pareto-scaled data from MetaboAnalystR across all 30 samples (27 bacterial extracts and 3 sterile controls) explained 76.7% of total variance along the first two components (PC1 = 56.0%, PC2 = 20.7%), revealing distinct clustering by growth medium, clear metabolic divergence from sterile media controls, and coherent temporal trajectories from day 1 to day 3 (Fig. 4e).

## Code Availability

The versions and parameters of all bioinformatic tools used in this work are described in the Methods and Technical Validation sections.

## Data Availability

All raw genomic sequencing data and the assembled genome of *Myxococcus xanthus* DK1622 have been deposited in the National Center for Biotechnology Information (NCBI) database under BioProject accession number PRJNA1479593 (https://identifiers.org/bioproject:PRJNA1479593) and BioSample accession number SAMN60983052 (https://identifiers.org/biosample:SAMN60983052). Raw sequencing reads are publicly available in the NCBI Sequence Read Archive (SRA): long-read Oxford Nanopore Technologies (ONT) data under run accession number SRR39215868 (https://identifiers.org/insdc.sra:SRR39215868) and short-read Illumina paired-end data under run accession number SRR39215869 (https://identifiers.org/insdc.sra:SRR39215869). The final, completely resolved, single-contig *Myxococcus xanthus* DK1622 chromosome assembly has been deposited in DDBJ/ENA/GenBank under accession number JCAFXF000000000 (https://identifiers.org/ncbi/insdc:JCAFXF000000000); the version described in this paper is version JCAFXF010000000.

All raw RNA-Seq data and processed files (gene counts, normalized counts, and differential expression results) have been deposited in the Gene Expression Omnibus (GEO) database under accession number GSE337295 and are available at the following URL: https://identifiers.org/geo:GSE337295.

All raw LC-HRMS data files (.raw format) and processed metabolite identification and quantification tables have been deposited in the MetaboLights repository under accession number MTBLS16304 and are available at the following URL: https://identifiers.org/metabolights:MTBLS16304.

## Author contributions

P.L. performed bioinformatic analyses, curated and deposited the datasets, prepared the figures, and wrote the manuscript.

O.I. performed the experiments, prepared bacterial cultures and samples for whole-genome sequencing, RNA-Seq, and LC-HRMS analyses, and wrote the manuscript.

M.L. prepared bacterial cultures and samples for RNA-Seq analysis.

M.R. performed LC-HRMS measurements and metabolomic data processing, and deposited metabolomic dataset.

A.L.S. conceived and supervised the project.

